# Predicting inbreeding tolerance reveals opportunities for accelerated diploid hybrid potato breeding

**DOI:** 10.64898/2026.11.26.769551

**Authors:** Kefas Luka Baiyi, Christopher Arlt, Stephanie Krey, Venkata Suresh Bonthala, Vanessa Prigge, Albert W. Schulthess, Julien Bruckmüller, Anja Kohlmorgen, Jolien Swankaert, Johannes W R Martini, Matthew Humphry, Hylke Hoogenberg, Delphine Van Inghelandt, Benjamin Stich

## Abstract

Inbreeding depression is the major barrier for the development of homozygous inbred lines that are required for diploid hybrid potato breeding. Here, we investigate whether genomic prediction (GP) leveraging genotypic and transcriptomic information can capture the genotype–environment interaction and epistatic effects of deleterious alleles in predicting inbreeding tolerance, thereby providing an advantage over approaches based on bioinformatically inferred deleterious burden or GWAS-informed marker-assisted selection. Our results showed that the GP approach outperformed the other two methods in predicting inbreeding tolerance by almost four-fold compared to the second-best approach, which was prediction using estimated deleterious burden. This result illustrates that the latter approach is more dependent on genotype–environment interaction and epistatic effects than originally expected. Differences in prediction accuracy of GP usng sequence variants or transcriptomic information to predict inbreeding tolerance were trait-specific and overall small. These findings suggest that inbreeding tolerance is shaped by genotype–environment interaction and epistasis beyond the aggregate burden of deleterious variants and that GP can exploit this complexity to overcome the major bottleneck in diploid hybrid potato breeding.

## 1 Introduction

Diploid hybrid potato breeding has emerged as a promising strategy for accelerating genetic improvement in potato (e.g., Jansky et al., 2016; Zhang et al., 2021). The advantages of this system include a faster rate of fixing beneficial alleles and purging deleterious ones (e.g., Jansky et al., 2016). The cultivation of hybrid potato from botanical seeds (true potato seeds, TPS) will additionally result in a higher multiplication coefficient (e.g., Jansky et al., 2016; Lindhout et al., 2011) as well as easier and cheaper long-term storage of TPS (e.g., Bethke et al., 2022; Jansky et al., 2016; Lindhout et al., 2011), while offering substantial phytosanitary benefits because fewer pathogens are transmitted via TPS than via tubers (e.g., Jansky et al., 2016; Lindhout et al., 2011).

However, self-incompatibility and inbreeding depression pose a challenge to achieving highly homozygous inbred lines which are the ideal parental component in diploid hybrid breeding also of potato (Lindhout et al., 2011; Zhang et al., 2019). Most diploid potatoes are self-incompatible due to a gametophytic system (Cipar et al., 1964; Porcher & Lande, 2005). Nevertheless, the S-locus inhibitor (*Sli*), which was originally identified in *S. chacoense*, confers self-compatibility (Hosaka & Hanneman, 1998) and was recently shown to occur widely in European and North American germplasm (Clot et al., 2020; Kaiser et al., 2021). In contrast, inbreeding depression, which is the reduced performance of progenies developed by selfing compared to that of their more heterozygous parents, remains the challenge in the breeding of diploid hybrid potatoes.

The major factor driving inbreeding depression is the presence of recessive deleterious alleles which are masked in the heterozygous state and become effective in the homozygous state through inbreeding (Charlesworth & Willis, 2009). So far, two different approaches have been proposed to support the development of inbred potato. The first approach is based on the cloning of deleterious alleles such as illustrated for plant vigor, plant survival (Zhang et al., 2019), and fertility (Zhang et al., 2021). The information generated in this way can be used as diagnostic markers in marker-assisted selection (MAS) programs or as targets for gene editing. The approach of cloning deleterious alleles, however, is expected to be only promising for large-effect variants.

The alternative approach is to exploit computational tools such as SnpEff (Cingolani et al., 2012) or SIFT (Ng & Henikoff, 2003) to predict deleterious mutations from nucleic acid sequences via predicted changes of the protein sequence. However, these tools cannot predict the effect of sequence variation in the non-coding portion of the genome. Recently, Wu et al. (2023) used a phylogenomic approach to identify and quantify evolutionary constraint sites in potato, where variations found at these sites were considered deleterious. The authors estimated the genomic evolutionary rate profiling (GERP) score as a quantitative measure of the effect of these constraint sites. Through this approach, deleterious variants in both coding and non-coding sites were identified in a diversity panel of diploid potato. The authors showed that based on GERP, it is possible to rank and select sequenced or genotyped individuals with respect to the potential of their progenies to suffer from inbreeding. Compared to the approach based on cloning and pruning/editing deleterious alleles, approaches exploiting predicted deleterious alleles for selection have the advantage to be more suited for covering also minor-effect loci. However, the latter approach assumes that the action of deleterious alleles is independent of the allele configuration in the rest of the genome and from environmental conditions.

Here, by evaluating a large panel of diploid potato breeding clones across two inbred generations and four contrasting environments–tested both per se and as selfed progeny bulks–we demonstrate that genomic prediction (GP) approaches integrating genotypic and RNA Sequencing (RNA-Seq)-based transcriptomic data successfully capture the genotype–environment interaction and epistatic-dependent effects of deleterious alleles on inbreeding tolerance. Despite the agronomic challenges of handling severely inbred, depressed material, we established a robust training and discovery population capable of delivering reliable prediction accuracy (PA) and uncovering the genetic architecture of complex traits related to inbreeding depression, thereby offering a powerful alternative to methods reliant on inferred deleterious burden or GWAS-informed MAS.

## 2 Results

### 2.1 Sequence data reveal distinct population structure in diploid breeding programs

The filtered RNA-Seq reads for the 2,123 genotypes from the two breeding programs showed high mapping rates against the *S. phureja* DM1-3 516 R44 v6.1 (Pham et al., 2020) (hereafter referred to as DM) reference genome even before the application of a mapping rate threshold (*≥* 60%), with average values of 91.36% (S_0_ genotypes) and 92.14% (S_1_ genotypes). Following quality filtering, we retained 95,492 sequence variants, which consisted of 70,364 SNP and 25,128 INDEL (hereafter referred to as full-variant-set) distributed across the 12 potato chromosomes (Supplementary Fig. 1a) for the 852 S_0_ and 1,202 S_1_ genotypes for downstream analyses. The first two principal components (PCs) from the full-variant-set portrayed genetic material from both breeders as two different groups with only a small overlap (Fig. 1). This is presumably caused by the independent pool construction and selection decisions of the two breeding companies.

**Figure 1:**
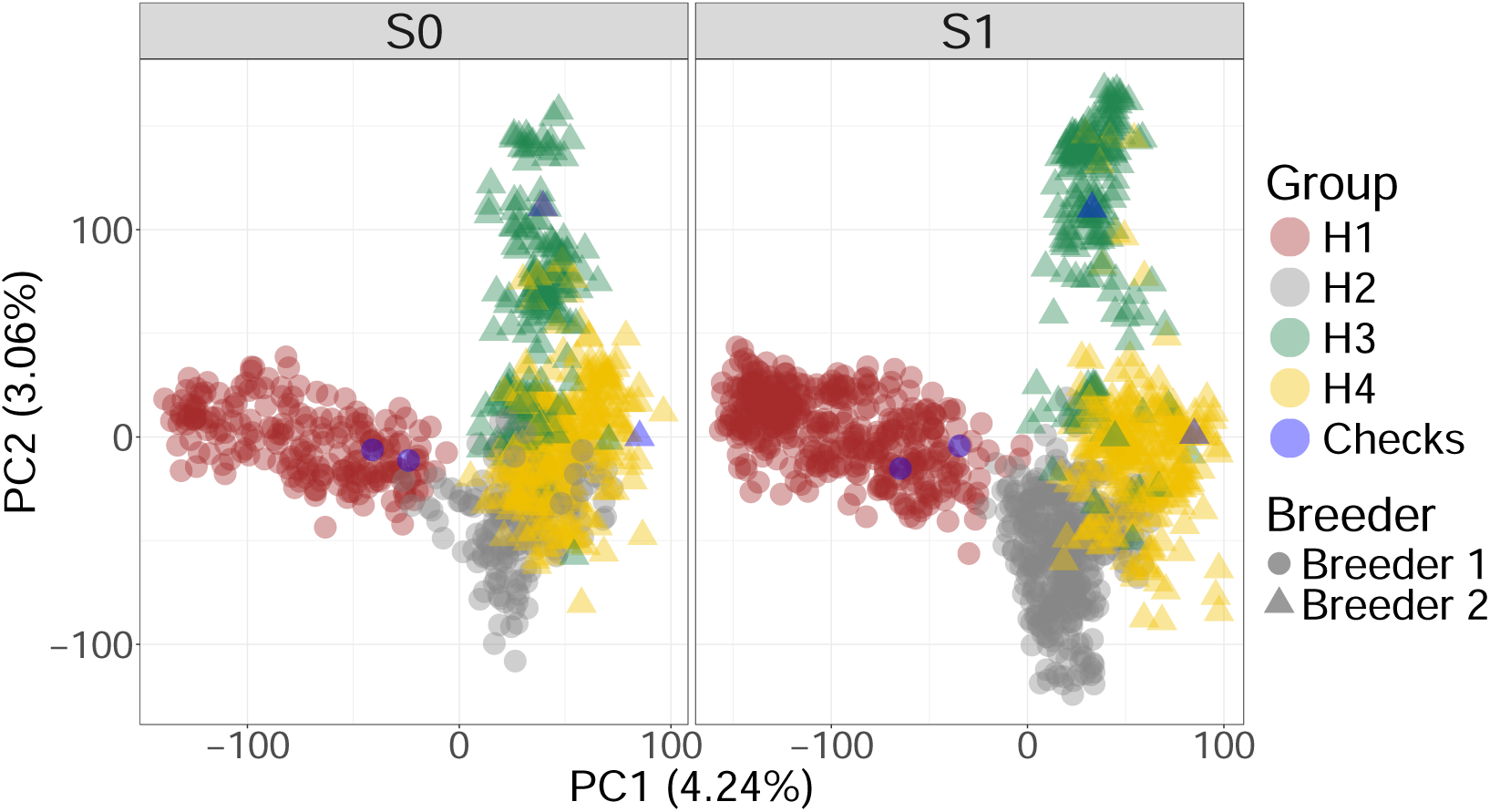
Biplot of the first two principal components based on 95,492 sequence variants showing the population structure of 852 S0 genotypes and 1,202 S1 genotypes. PC1 and PC2 refer to the first and second principle components, respectively, which explained together 7.30% of the total variance. The different shapes and colors represent the breeders and the genetic group of their germplasm, respectively.

The short history of diploid hybrid potato breeding (Lindhout et al., 2011; Zhang et al., 2021) explains the low level of genetic differentiation between genetic pools, where mean genome-wide F*_ST_* values of 0.03 and 0.02 were observed for the S_0_ inbred generation of the two breeders (Supplementary Fig. 2a&c). Nevertheless, we observed as expected an increased differentiation between genetic pools, with inbreeding increasing from 0.02 in S_0_ to 0.04 in S_1_ genotypes. In contrast, gene diversity, which is a measure of genetic diversity remained broadly similar between generations, with mean values ranging from 0.25 – 0.26 in S_0_ and 0.23 – 0.24 in S_1_ genotypes (Supplementary Fig. 3). Our results suggest that despite the observed differentiation between breeders and genetic groups the level of differentiation is still low enough to allow their combination in GWAS and GP analyses provided that population structure and relatedness are accounted for.

### 2.2 Phenotypic variation and heritability of inbreeding tolerance

In this study, the inbreeding tolerance of S_0_ and S_1_ genotypes was phenotypically assessed as survival rate and vigor of S_1_ and S_2_ genotypes that were generated by selfing individuals of the previous generation. The comparison of statistical models revealed that the model assuming a homogeneous genetic variance across the germplasm of both breeders and a heterogeneous residual variance among locations (Framework 1 in Methods section) fitted the data best for both inbreeding related traits as well as both inbred generations (Supplementary Table 1). Based on this model, adjusted entry means (AEM) were calculated. While negligible differences were found for survival rate between the S_1_ (0.48) and S_0_ (0.47) genotypes, a considerably reduced vigor was observed for the S_1_ (4.09) compared to the S_0_ (4.51) genotypes consistent with increased inbreeding depression. However, when considering the distribution of AEM of both traits across both inbred generations, a normal distribution with more variation in the S_1_ compared to S_0_ genotypes was observed. This observation is presumably due to segregation in terms of inbreeding tolerance, which is in line with the quantitative genetic theory that inbreeding leads to greater genetic variance among inbred lines and, consequently, greater differentiation among genotypes (Falconer & Mackay, 1996). The observed weak correlation between inbreeding tolerance and variant-based homozygosity of *≥* -0.23 for each inbred generation (Fig. 2a&b) suggested that variation in inbreeding tolerance was only weakly explained by genome-wide homozygosity. Notwithstanding this outcome, the moderate (0.59) to high (0.78) broad-sense heritability observed in this study for both traits and inbred generations (Fig. 2a&b), implies that the observed large variation for inbreeding tolerance within both breeding programs and genetic pools has a strong genetic basis. This in turn suggests that at least in the short-term, progress can be made with respect to improving inbreeding tolerance by breeding.

**Figure 2:**
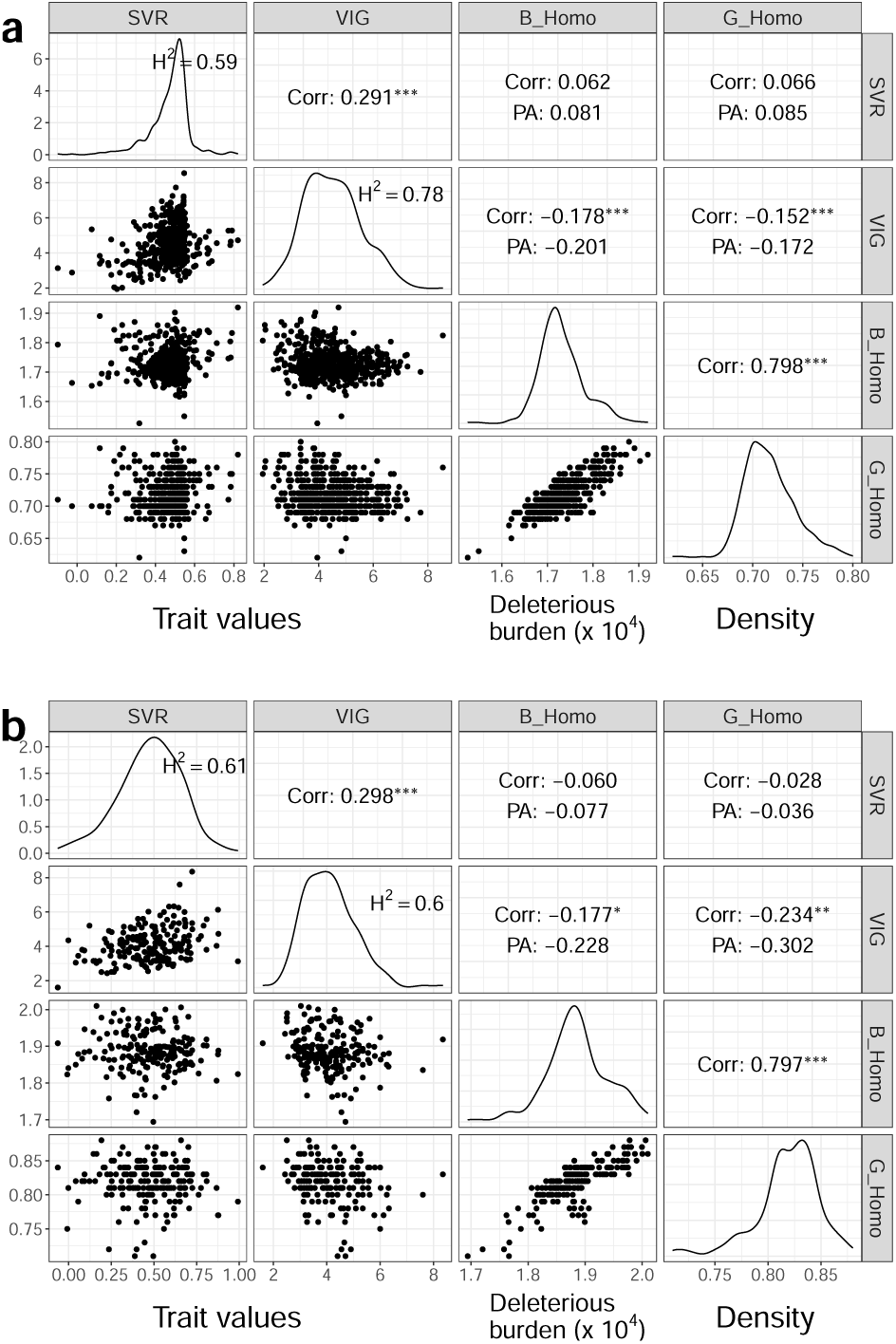
Correlation and prediction accuracy (PA) of homozygous deleterious burdens (B_Homo) estimated from 8,383 deleterious sequence variants with GERP *≥* 2.75 according to Wu et al. (2023), genome homozygosity (G_Homo) based on 95,492 sequence variants on inbreeding tolerance assessed as survival rate (SVR) and vigor (VIG) of progenies created by selfing (**a**) S_0_ and (**b**) S_1_ genotypes. Heritabilities on an entry mean basis (H^2^) for SVR and VIG of S_0_ and S_1_ genotypes are shown in the density plot in (**a**) and (**b**), respectively.

### 2.3 Genetics of inbreeding tolerance in diverse breeders’ germplasm

Previous studies in diploid potato have associated genomic loci with traits affected by inbreeding depression. For instance, Zhang et al. (2019) identified two large-effect deleterious recessive alleles, *plant architecture 1 (pa1)* on chromosome 1, and *plant architecture 2 (pa2)* on chromosome 5 associated with plant vigor, and linked another recessive allele, *abnormal rooting (ar1)* on chromosome 1 to plant survival. Further, Zhang et al. (2021) identified and validated a large-effect deleterious allele of *flower bud abortion (fba1)* on chromosome 2 associated with plant fertility under inbreeding. These findings are in contrast to the GWAS-informed MAS results of our study. We found no significant association under the additive model between the full-variant-set and the traits survival rate and vigor among the S_0_ genotypes (Fig. 3a&b), and only three small-effect associations were identified in the S_1_ genotypes (Fig. 3e). One explanation for the difference in the detected loci is how the traits were assessed. Our study phenotyped survival rate as the proportion of surviving plants six weeks after transplanting TPS-derived seedlings into the field on a plot level, whereas Zhang et al. (2019) considered plant survival based on the nature of seedling rooting during seedling development on an individual plant level under controlled conditions. However, the more likely reason for the drastic difference in genetic complexity are the genetic underpinnings of the examined germplasm. We explored genotypes derived from 275 full-sib families, whereas the germplasm studied by Zhang et al. (2019, 2021) were derived from three founders (PG6226, PG6235, and PG6359) that might not be representative of the entire genetic material used in a diploid potato breeding program. Additionally, such major loci may become purged early on in germplasm advanced in breeding programs. The absence or only weak signals associated with vigor and survival rate suggested that inbreeding tolerance in the examined material is polygenically inherited. As a consequence, GWAS-informed MAS signals resulted in very low PA (0.01; Fig. 4b), which was estimated by dividing the Pearson’s correlation (i.e., correlation between the observed and predicted means of the validation set or the correlation between observed means and deleterious burdens which is explained in detail in the following section) by the square root of the trait’s heritability. The low PA of the GWAS-informed MAS approach implies that alternative approaches are needed to predict inbreeding tolerance.

**Figure 3:**
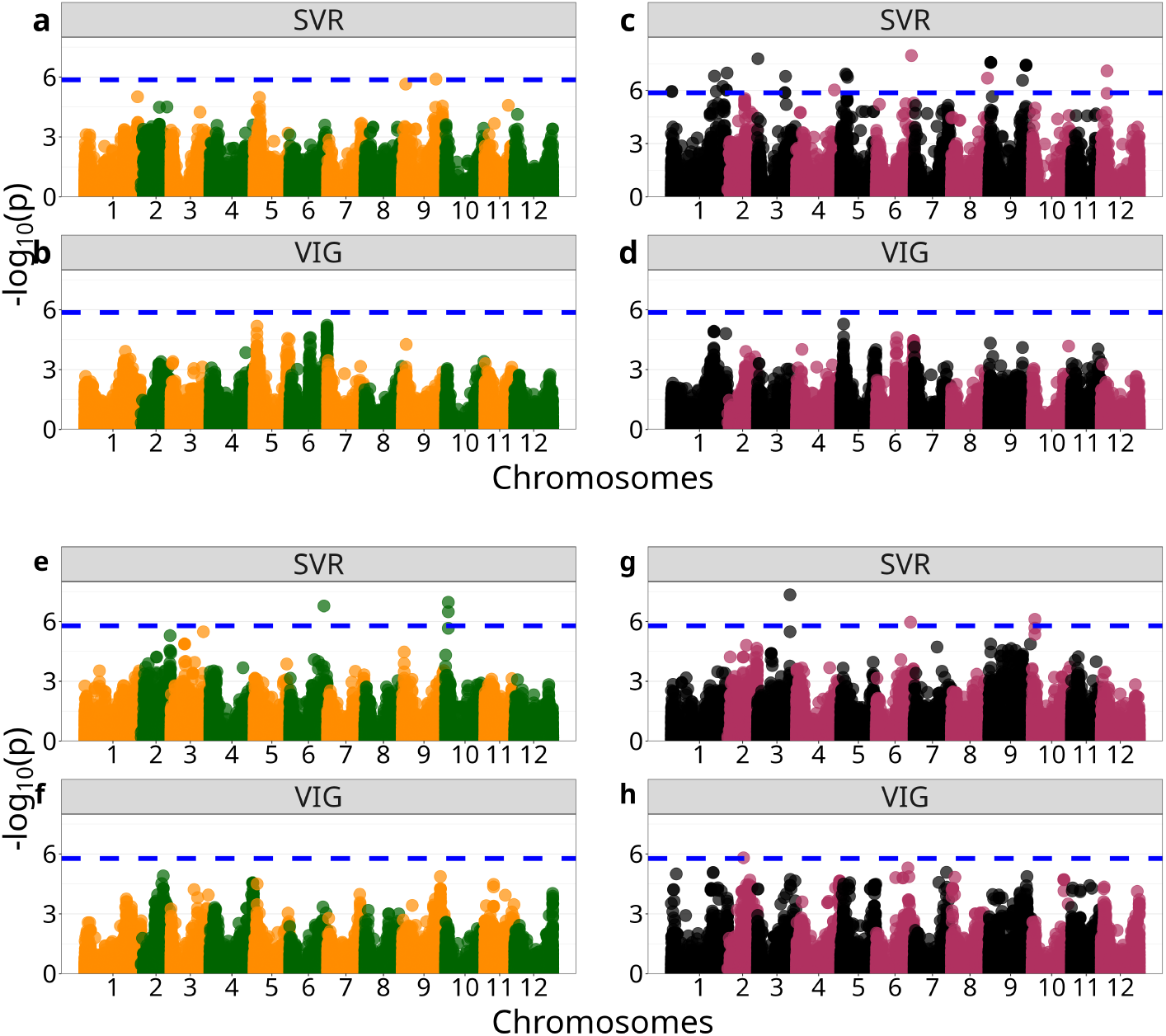
Manhattan plots of the association between 95,492 sequence variants and inbreeding tolerance assessed as survival rate (SVR) and vigor (VIG) of progenies created by selfing S_0_ and S_1_ genotypes. Association of both traits of S_0_ genotypes with respect to their (**a**,**b**) additive and (**c**,**d**) dominance effects, and of S_1_ genotypes with respect to their (**e**,**f**) additive and (**g**,**h**) dominance effects. The yellow and green colors refers to alternating color of variants within chromosomes in the additive effect, while the black and magenta colors refers to alternating color of variants within chromosomes in the dominance effect. Significance threshold (blue dashed line) was calculated based on the effective number of markers (Li et al., 2012).

**Figure 4:**
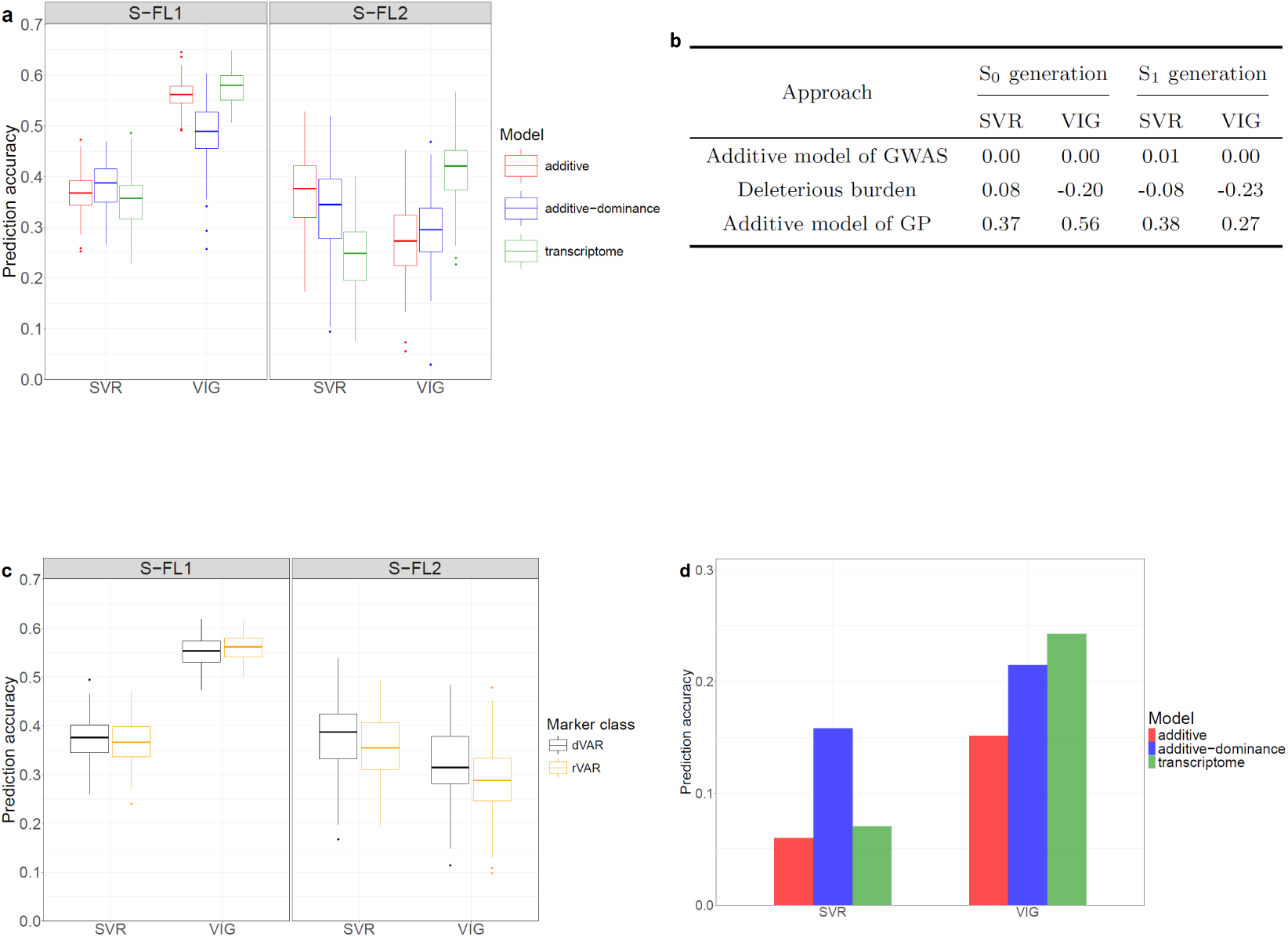
Prediction accuracy (PA) of genomic prediction (GP) models, variants from genome-wide association studies (GWAS), and deleterious burden for inbreeding tolerance assessed as survival rate (SVR) and vigor (VIG) of progenies created by selfing S0 and S1 genotypes. (**a**) GP within generations using 95,492 sequence variants which considered additive, additive-dominance effects, and 31,144 gene expression features of transcriptome information of S0 (S-FL1) and S1 genotypes (S-FL2) in a fivefold cross validation with 100 replications. (**b**) Median PA for GWAS-informed MAS, deleterious burden derived, and GP of inbreeding tolerance. (**c**) GP within generations using 8,100 randomly selected deleterious sequence variants (dVAR) and random variants (rVAR), the random resampling of the two marker classes was replicated 100 times in a fivefold cross-validation considering additive effects. (**d**) GP across generations using 95,492 sequence variants and 31,144 transcriptome features where the genotypic and phenotypic information of the S0 genotypes were used to predict the inbreeding tolerance of the S1 genotypes.

### 2.4 Deleterious burden-based prediction of inbreeding tolerance

The approach recently proposed by Wu et al. (2023) exploits the GERP score where a higher score corresponded to a higher deleterious effect. From the full-variant-set, 16,685 variants (SNP plus INDEL) were found within these constraint sites in our study. Of these variants, 8,383 had a GERP score *≥* 2.75, which designates a deleterious effect according to Wu et al. (2023) and were hereafter referred to as deleterious (dVAR). The remaining 78,807 were designated as random variants (rVAR). The dVAR were genome-wide distributed across all 12 chromosomes (Supplementary Fig. 1b), and the distribution of their minor allele frequency (MAF) was similar to that of the rVAR (Supplementary Fig. 4a). A Tukey’s HSD post-hoc test revealed that the average GERP scores were significantly higher for SnpEff predicted variants with medium compared to low effects (p-value *<* 1.0 x 10*^−^*^7^) and those with high compared to low effects (p-value *<* 1.1 x 10*^−^*^2^). We observed no significant difference between the average GERP scores and variants with predicted medium and high effects (Supplementary Fig. 4b). Nevertheless, in accordance with Wu et al. (2023), we exploited the deleterious burden estimated from dVAR for predicting inbreeding tolerance. As expected, the average homozygous deleterious burden (estimated as the sum of GERP score of deleterious variants in homozygous state) of S_1_ genotypes was significantly higher (1.89 x 10^4^, p-value *<* 2.2 x 10*^−^*^16^) compared to that of S_0_ genotypes (1.75 x 10^4^; Supplementary Fig. 5).

The regression of the individual-level homozygous deleterious burden (GERP score *≥* 2.75) against the phenotypically assessed inbreeding tolerance of the S_0_ genotypes showed a weak but significant negative correlation with vigor (r = -0.18, p-value *<* 5.8 x 10*^−^*^5^, PA = -0.20). This negative PA or correlation between inbreeding tolerance and the homozygous deleterious burden is expected due to the effects of inbreeding depression. To compare the PA obtained from both GWAS-informed MAS and GP (described below) with that obtained from the homozygous deleterious burden, we considered the absolute mean value of PA across inbreeding tolerance traits obtained from the latter. The correlation of the homozygous deleterious burden was weaker and positive for survival rate (r = 0.06, p-value *>* 0.05, PA = 0.08). In the S_1_ inbred generation, the homozygous deleterious burden of the S_1_ genotypes was negatively correlated with vigor (r = -0.18, p-value *<* 1.4 x 10*^−^*^2^, PA = -0.23). Finally, we observed that when using only those dVAR with a higher, i.e., more deleterious threshold (GERP score *>* 3.5) according to Wu et al. (2023), the correlation of the homozygous deleterious burden with inbreeding tolerance traits were similar to that described for a GERP score *≥* 2.75 (Supplementary Fig. 6). These observations together indicate that the approach of estimating inbreeding tolerance based on the deleterious burden is more dependent on genotype–environment interaction and epistasis than originally anticipated and, thus may be of limited use for diploid hybrid potato breeding. Therefore, we evaluated the capability of GP for inbreeding tolerance of S_0_ and S_1_ genotypes.

### 2.5 Genomic and transcriptomic prediction of inbreeding tolerance

In addition to the aforementioned full-variant-set, we also exploited here the gene expression information of 31,144 genes for prediction. PA after cross-validation within inbred generations was moderate (0.25) to high (0.58) for survival rate and vigor in both inbred generations when considering the full-variant-set or transcriptomic information for predictions (Fig. 4a). Across both traits and inbred generations, the transcriptome model showed the highest PA (0.40), followed closely by the additive (0.39), and the additive-dominance model (0.38) of the full-variant-set. Specifically, the transcriptome model showed the highest PA for vigor in both inbred generations, and this improvement compared to the additive and additive-dominance model using sequence variants was greater in the S_1_ inbred generation (48%) than the S_0_ inbred generation (10%). Hence, independent of the applied predictors, the GP model achieved the highest PA for inbreeding tolerance. It’s PA was almost four-fold (0.40) higher than that of the second-best approach (0.11), which predicted inbreeding tolerance from the homozygous deleterious burden (Fig. 4b). These results highlight the potential of the application of GP for predicting inbreeding tolerance not only in diploid potato breeding but also in other species. The reason for this improvement lies in the ability of the GP model to capture the variation of both major and minor-effects loci affecting inbreeding tolerance in a context (e.g., genetic background, environment) dependent manner, likely due to linkage disequilibrium between markers and the true deleterious variants.

As outlined above, our results indicate that the direct prediction of inbreeding tolerance was ineffective based on the regression of deleterious burden obtained from dVAR. However, we also tested if the use of dVAR is advantageous in the context of GP. Across both traits and inbred generations, only a marginal advantage was observed when using dVAR compared to rVAR for prediction (Fig. 4c). This small difference is presumably due to the fact that dVAR have higher effects on fitness traits compared to rVAR, and their inclusion in GP model can capture more of the genetic variance affecting the inbred phenotype. The same trend was true when comparing the PA using the dVAR over the full-variant-set.

In GP across inbred generations where the inbreeding tolerance of the S_1_ genotypes was predicted from the performance of their parental S_0_ genotypes, low (0.06) to moderate (0.24) PA was observed for survival rate and vigor across the three examined models (Fig. 4d). The PA in this analysis was less than half of that observed for the within inbred generation analysis for both traits across the three models (Fig. 4a&d). This difference in PA was presumably caused by inbreeding which led to more alleles being fixed in the S_1_ genotypes than their parental S_0_ genotypes (Supplementary Fig. 2). This implies that a reduction in genetic diversity leads to a reduced PA when the inbreeding tolerance of progeny is predicted using only their parental information. Nevertheless, the PAs generated by GP in this more complex scenario were on average across all three GP models higher (36%) than those possible with the prediction based on the homozygous deleterious burden, thus, illustrating their potential.

## 3 Discussion

Together with the establishment of genetic pools, the development of homozygous parental inbred lines either via doubled haploid production or recurrent selfing is key for a commercially successful product development in hybrid breeding programs (Li et al., 2022). Manual self-pollination of individual potato genotypes which is needed to develop inbred lines, requires significant resources in a breeding program. Unfortunately, inbreeding depression causes a reduction in the fertility and eventual death of progenies created by selfing, leading to significant loss of resources. The efficiency of such programs could be dramatically increased if manual selfing could be prioritized on those genotypes from which viable progenies can be expected. A focus on genotypes tolerant to inbreeding and their use as a parent in new crosses would also accelerate the genetic gain for inbreeding tolerance of the whole breeding population.

We assessed two traits, namely survival rate and vigor, on the progenies generated by selfing (Supplementary Fig. 1c) to characterize their parent’s potential to produce viable progenies which we designated as inbreeding tolerance. In our study, inbreeding tolerance of genotypes was considered instead of their inbreeding depression because the latter trait is more difficult to assess in the context of commercial breeding programs. This is because the parental genotypes are not necessarily available for inclusion in the same experiment or their high number would dramatically increase the experimental effort. Furthermore, this procedure to rank inbred genotypes based not only on testcross but also per se performance corresponds to that of other hybrid crops (Bernardo, 1990; Mihaljevic et al., 2005). Notably, inbreeding tolerance in our study does not capture the deleterious effects during embryo and endosperm formation leading to inviable seeds.

We evaluated three different approaches for prioritizing the genotypes for inbred production – GWAS-informed MAS, prediction based on deleterious burden, and GP. The GP approach outperformed the GWAS-informed MAS approach (Fig. 4b). The superior performance of GP over GWAS-informed MAS was expected, as GP exploits thousands of genome-wide markers simultaneously and can therefore capture the combined effects of numerous genes, whereas GWAS-informed MAS targets only a few markers with large and significant effects (Meuwissen et al., 2001). However, it was surprising to observe a clear improvement of GP compared to the prediction based on the estimated homozygous deleterious burden, which was recently proposed for developing inbreds in the context of diploid hybrid potato breeding (Wu et al., 2023). A possible explanation for this observation is that we sampled in our study only the dVAR in the coding regions while Wu et al. (2023) also examined those in non-coding regions of the genome. However, theoretical considerations suggest that this is expected to only influence the variance of the estimator but not the expected value of the estimate itself or the ranking of the genotypes (van Inghelandt et al., 2010). More likely, our observation suggests that not all deleterious alleles have the same effect, which is an underlying assumption of the approach by Wu et al. (2023). Furthermore, it is possible that deleterious alleles are context-dependent, i.e., deleterious alleles only have an impact or a stronger effect in some genetic backgrounds or in certain environmental conditions. Thus, we recommend GP for prioritizing potato genotypes for selfing to predict inbreeding tolerance in diploid hybrid potato breeding programs.

## 4 Conclusions

By examining the prediction accuracy of three different approaches on inbreeding tolerance across inbred generations, we showed that GP outperformed the second-best approach which was prediction based on estimated deleterious burden by almost four-fold. This is presumably because inbreeding tolerance is in addition to the aggregate burden of deleterious variants also shaped by genotype–environment interaction and epistasis. GP can cope with this complexity and therefore it can be an important tool to overcome the major bottleneck in diploid hybrid potato breeding.

## 5 Materials and methods

### 5.1 Genetic material and experimental design

A total of 900 genetically diverse diploid S_0_ genotypes and a random subset of S_1_ progenies obtained through selfing those S_0_ plants were evaluated and were designated in the following as the S_0_ inbred generation of our study (Supplementary Fig. 1c). The 900 S_0_ genotypes belong to 275 different full-sib families and were the progenies of crosses involving breeding lines from the diploid breeding programs of the two potato breeding companies SaKa Pflanzenzucht GmbH & Co. KG, Germany (SaKa) and Aardevo B.V., The Netherlands (Aardevo). The two breeders contributed 414 S_0_ and 486 S_0_ genotypes. The assignment of genetically distinct pools was realized based on information within their breeding programs and was provided by the respective breeding company. The S_0_ genotypes and their S_1_ progenies (used as proxy of the deleterious load of the S_0_) were evaluated in greenhouse and field environments, where each breeder cultivated for proprietary reasons only their own germplasm together with four production checks for each experiment as explained in detail below.

The greenhouse evaluation consisted of one greenhouse trial (T-GH1 trial) for the S_0_ genotypes, while the field evaluation consisted of two trials: one with plants grown from TPS (S-FL1 trial), where a plot contained a family of genetically distinct S_1_ plants, and the other with plants grown from tubers (T-FL1 trial), where a plot contained clonally propagated and thus genetically identical S_0_ plants (Supplementary Fig. 1c). Except for the greenhouse evaluation by one of the breeders which used a lattice design with two replications for all entries, all other trial evaluations by both breeders were based on an augmented block design in which only the four checks were replicated in each trial location.

In the T-GH1 trial (tuber-based greenhouse trial), S_0_ genotypes were planted from tubers in the winter of 2022/2023 in Nagele (Aardevo, The Netherlands) and Windeby (SaKa, Germany). At anthesis, the S_0_ plants were manually self-pollinated to obtain S_1_ TPS. The S_1_ TPS were extracted from the berries and S_1_ having up to 456 TPS were used for the S-FL1 trial (Supplementary Fig. 1c).

The inbreeding tolerance of the S_0_ genotypes was assessed based on the performance of a bulk of their S_1_ progenies in the S-FL1 trial (TPS-based field trial). Up to 228 S_1_ TPS per S_0_ per location were sown and raised in a nursery in spring 2023. About six weeks after sowing, the TPS seedlings were transplanted to two field sites per breeder, R1-Nagele and R2-Nagele (Aardevo, The Netherlands) as well as Windeby and Ranzin (SaKa, Germany). The four production checks, which were the selfed progenies of the checks, were replicated in each trial location per breeder. At each of the two sites per breeder, up to 70 random S_1_ seedlings per S_0_ genotype were transplanted. The survival rate and vigor were used to estimate the inbreeding tolerance of the S_0_ genotypes. The survival rate of each S_0_ genotype was assessed as the proportion of the stand count of its possible maximum (70 S_1_ seedlings) six weeks after transplanting, while vigor was assessed as the average of foliage development (which included plant height, plant size and number of leaves and stems) of the first 10 S_1_ seedlings per plot to prevent bias arising from the phenotyping of only the most vigorous seedlings. Finally, tubers of the superior S_1_ clones were harvested and became the starting material of the S_1_ inbred generation which is described below. In spring 2023, the S_0_ genotypes that were planted in the previous winter in the T-GH1 trial were also planted in the T-FL1 trial (tuber-based field trial) to evaluate their performance under field conditions. Up to four tubers per S_0_ plot were planted in Nagele (Aardevo, The Netherlands) and Windeby (SaKa, Germany). Similar to the T-GH1 trial, the S_0_ together with the S_0_ of the four production checks were evaluated on a per-genotype basis. To obtain genotypic information on the 900 S_0_, leaf samples were collected from the S_0_ genotypes for RNA-Seq in this trial by both breeders as described in the next section.

In the S_1_ inbred generation, 1,223 S_1_ genotypes of different S_0_ genotypes from the S-FL1 of the S_0_ inbred generation and a random subset of their S_2_ progenies were evaluated, where both breeders contributed 773 and 450 S_1_ genotypes. The experimental set-up in the S_1_ inbred generation was the same as in the S_0_ inbred generation. Briefly, for each selected S_1_ genotype, harvested tubers from the S-FL1 trial were planted in the greenhouse in the winter of 2023/2024 (T-GH2 trial). One of the breeders collected leaf sample for RNA-Seq of their S_1_ genotypes in this trial. During anthesis, the S_1_ genotypes were manually self-pollinated to obtain S_2_ TPS. S_2_ genotypes with sufficient TPS were used for the S-FL2 trial. The inbreeding tolerance of the S_1_ genotypes was assessed based on the performance of a random bulk of their S_2_ progenies in the S-FL2 trial in summer 2024 by evaluating the traits survival rate and vigor as explained above for the S-FL1 trial. In spring 2024, the S_1_ genotypes that were planted in the T-GH2 trial the winter before were also planted as tubers in the T-FL2 trial to assess their performance under field conditions which also followed the same design as T-FL1 trial. The other breeder collected leaf sample for RNA-Seq of their S_1_ genotypes in this trial.

### 5.2 Transcriptome analyses

#### 5.2.1 RNA extraction, library preparation, and sequencing

A single large leaflet from each S_0_ genotype was harvested during the onset of flowering in the T-FL1 trial by each breeder, while the leaf sampling of each S_1_ genotype was performed by one breeder in T-GH2 and the other breeder in T-FL2 trials (Supplementary Fig. 1c). The entire leaf sampling was finished within 1 – 2 hours (11:00 – 13:00). Plant material was immediately frozen in liquid nitrogen and later ground. From 50 mg of plant material, total RNA was extracted using TRIzol reagent (Thermo Fisher, USA). The manufacturer’s protocol was adapted as described by Arlt et al. (2023) to fit a 96-well format. Total RNA concentration was quantified using a spectrophotometer. A total of 75 extractions were randomly selected from the S_0_ genotypes for total RNA quality assessment using a Fragment Analyzer (Agilent, USA).

The full-length RNA-Seq libraries were constructed for each of the S_0_ and S_1_ genotypes using the miniaturization approach described by Arlt et al. (2023). In brief, 1 *µ*g of total RNA was used as input for poly-A enrichment in order to capture the mRNA (Vazyme, China). VAHTS Universal V6/V10 RNA-Seq Library Prep Kit for Illumina (Vazyme, China) was used to construct the full-length mRNA. The process was miniaturized by reducing the reagent volume to 25% of the original amount (Arlt et al., 2023). Selection based on DNA size and subsequent clean-up of other molecules was performed using magnetic DNA Clean Beads (Vazyme, China). Apart from miniaturization, the manufacturer’s protocol was followed targeting 250 – 450 bp long inserts.

Libraries were sequenced at BGI (China) using the DNBSEQ-T7 platform. The 900 S_0_ samples were pooled, sequenced, and demultiplexed to yield 150 bp paired-end reads with an average of 47 million reads per sample. The 1,223 S_1_ samples were also pooled, sequenced, and demultiplexed to yield 150 bp paired-end reads with an average of only 35 million reads per sample because of their lower heterozygosity.

#### 5.2.2 Mapping, expression quantification, and variant calling

From the raw reads of the 900 S_0_ and 1,223 S_1_ samples, duplicated reads due to PCR were removed using Nubeam-dedup (Dai & Guan, 2020) and the quality of the raw reads was assessed using FastQC v0.12.1 (Andrews, 2019). Trim Galore v0.6.10 (Krueger, 2015) was used to trim adapter sequences. Using a random subset of 72 S_0_ samples, the mapping rate of the samples was assessed against three potato reference genomes, namely: DM (Pham et al., 2020), the diploid clone derived from the cultivar Agria v1.0 (Freire et al., 2021), and Solyntus v1.1 (van Lieshout et al., 2020). The highest mapping rate on average across the 72 samples was observed when using DM (91.8%, compared to Solyntus (89.8%) and Agria (89.0%)) and, was therefore selected as the reference genome for all downstream analyses considering that reference bias may influence variant detection, particularly in genetically diverse germplasm. Filtered reads of the 900 S_0_ and 1,223 S_1_ samples were then mapped to DM using STAR aligner v2.7.10b (Dobin et al., 2013) allowing a mismatch rate of 1 variant per 10 bp. Mapping rate threshold was set to *≥* 60%, and samples with a mapping rate below this threshold were removed. Samtools v1.13 (Danecek et al., 2021; Li, 2011; Li & Barrett, 2011; Li et al., 2009) was used to sort the mapped reads, mark duplicated reads, retain uniquely mapped reads, and remove unmapped and multi-mapped reads.

The sorted and filtered mapped reads were used to determine the read count per transcript using htseq-count v0.11.3 (Anders et al., 2015). The count per transcript was converted to count per gene. The count per million (CPM) method (Robinson et al., 2010) was then used to apply a between-sample normalization of the read counts. Genes with identical counts across all samples were removed. Since the four checks were replicated, a consensus read count was estimated for each check by averaging the read counts per gene.

The sorted and filtered mapped reads were used for variant calling using BCFtools v1.10.2 (Li et al., 2009). The following filtering criteria were applied for sequence variants (SNP and INDEL): variant call rate *>* 0.90, sample call rate *≥* 0.50, quality score *>* 997, median read depth per S_0_ sample *≥* 10 for both SNP and INDEL variants, median read depth per S_1_ sample *≥* 5 for SNP and *≥* 10 for INDEL variants, and heterozygote read depth (applied to SNP only due to their higher heterozygote read depth compared to INDEL) *>* 10 for the S_0_ and *>* 5 for the S_1_ samples. The difference in the filtering depth of variants between S_0_ and S_1_ was due to differences in sequencing depth. The S_0_ and S_1_ variants were then merged and variants that overlapped between both datasets were selected. Afterwards, variants with minor allele frequency *<* 0.01 were removed. Additionally, multiallelic, monomorphic, and non-chromosomal variants were removed. A consensus sequence was estimated for each check by averaging the allele dosage for each variant or selecting the most frequent one. The Wright equilibrium method (Wright, 1922) was used to impute missing values of variants. Furthermore, variant information of the germplasm was checked by each breeder for plausibility against the available information within their breeding programs (i.e., pedigree or genotyping information). Samples that failed this check were removed from subsequent analyses. Based on this filtering, 852 S_0_ and 1,202 S_1_ genotypes were obtained, containing a total of 95,492 sequence variants and 31,144 transcriptome information.

### 5.3 Statistical analyses

#### 5.3.1 Population structure and gene diversity analyses

The filtered full-variant-set was used to examine the population structure of all S_0_ and S_1_ genotypes using a principal component analysis (PCA) based on allele frequency information. Nei’s gene diversity (Nei, 1987) was estimated as a measure of the genetic diversity on a per-breeder basis and per-pool basis. The standard error (SE) of the gene diversity was also estimated using a bootstrapping strategy. Fixation index (Wright, 1952) was estimated as a measure of the genetic differentiation between groups. The subgroup differentiation was further estimated using each pool of a breeder per inbred generation as a subgroup.

#### 5.3.2 Analyses of phenotypic values

In both inbred generations, the correction of environmental effects across the experiments of the two breeding partners was calculated based on the checks. In brief, for each trait, the mean of the four checks of each environment was used to standardize a linear adjustment for all observations.

In order to evaluate the contribution of different experimental factors to trait variation, likelihood ratio tests (LRT) were performed using three different frameworks.

In the first framework (Framework 1), the null model assumed a homogeneous genetic variance across the germplasm of the breeders and also a homogeneous residual variance across locations according to the model below:

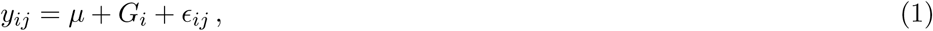

where *y_ij_* was the phenotype of the *i^th^* genotype in *j^th^* location, *µ* the general mean, *G_i_* the effect of the *i^th^* genotype considered as a random effect, and *ɛ_ij_* the residual term.

The genetic and residual variances were assumed to follow a normal distribution with 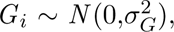 and 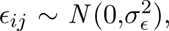 respectively.

The alternative model assumed a homogeneous genetic variance and a location-specific residual variance. The residual variance was also assumed to follow a normal distribution with 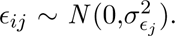.

Model selection was based on LRT between the null and alternative models. The model that fitted best the data for each trait was selected and applied to estimate the AEM across breeders. In the estimate of the AEM, the genotypic effect in the selected model was treated as fixed effect. The variance components from the selected model were used to estimate the broad-sense heritability of traits. Heritability on an AEM basis was calculated for each trait based on the formula by Piepho and Möhring (2007):

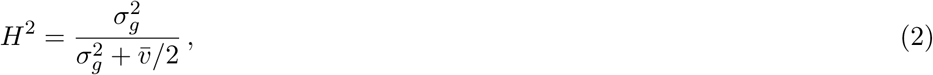

where *H*^2^ was the broad-sense heritability, 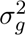 the genetic variance, and *v̄* the mean variance of the difference between two AEM.

To better understand the distribution of the genotypic variance, we examined the contribution of different factors in additional frameworks.

The selected model of Framework 1 was taken as the null model in both the second (Framework 2) and third (Framework 3) frameworks. The alternative model assumed a breeder-specific genetic variance for Framework 2 and a pool-specific genetic variance per breeder for Framework 3. The residual variance of the alternative models in Framework 2 and 3 was as in the selected model of Framework 1.

In both S-FL1 and S-FL2 trials of the S_0_ and S_1_ inbred generations, respectively, the genetic variance was estimated from all entries.

All models in the above scenarios were fitted using the software ASReml-SA v4.2 (Gilmour et al., 2021).

### 5.4 Predicting inbreeding tolerance

To predict inbreeding tolerance of the S_0_ and S_1_ genotypes, which was phenotypically assessed as survival rate and vigor as described above, three different approaches were employed: (i) variant-based homozygosity estimated from sequence variants or deleterious burden estimated from deleterious variants, (ii) marker-effects estimated from GWAS of inbreeding tolerance, and (iii) GP of inbreeding tolerance.

#### 5.4.1 Variant-based homozygosity and deleterious burden

The variant-based homozygosity for each of the S_0_ and S_1_ genotype was estimated from the full-variant-set as the number of homozygous loci divided by the total number of loci and its relationship with inbreeding tolerance was determined.

Recently, evolutionary constraint sites were identified and quantified in potato (Wu et al., 2023). Based on dVAR, the homozygous deleterious burden of each S_0_ and S_1_ individual in this study were estimated according to Wu et al. (2023). The PA of this approach was estimated by dividing the Pearson’s correlation between the observed means and deleterious burdens by the square root of the trait’s heritability. Further, the potential variant effect of the 16,685 variants found within constraint sites were computed using SnpEff, and compared to the predicted variant effects from the GERP score of the same variants.

#### 5.4.2 Genome-wide association studies

The regression approach described above assumes that each sequence or deleterious variant has the same effect. As this assumption is presumably too simplistic, the effect and contribution of each variant (from the full-variant-set) to the inbreeding tolerance was evaluated in both inbred generations applying GWAS with the R package *GWASpoly* (Rosyara et al., 2016). In this analysis, additive and dominance (diplo-general) marker-effects models were considered. The P + K model was used to control for population structure (Stich et al., 2008) and the first three principal components from the full-variant-set were treated as fixed effects. The leave-one-chromosome-out (LOCO) method (Yang et al., 2014) was used to construct the genetic relatedness matrix according to the formula **MM***^′^*. **M** was a centered genotypic matrix with the dimensions *n × m* where *n* was the number of genotypes, and *m* the number of variants, while **M***^′^* was the transpose of **M**. A Bonferroni-like method based on the effective number of markers was used to control for multiple testing (Li et al., 2012). To estimate the PA of the GWAS model, only significant sequence variants associated with inbreeding tolerance were considered and these variants were fitted into a linear regression model as described below:

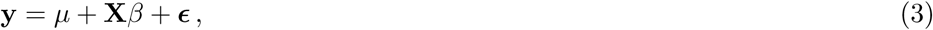

where **y** was the vector of the AEM of the examined trait, *µ* the mean, **X** the incidence matrix of marker effects, ***β*** the vector of marker effects, and ***ɛ*** the residual term.

The PA of this approach was estimated by dividing the Pearson’s correlation (i.e., correlation between the observed and predicted means of the validation set) by the square root of the trait’s heritability. PAs were estimated in 100 different fivefold cross-validations runs, where the significant associations from the model without cross validation were considered in the training set.

#### 5.4.3 Genomic prediction

In the first step, i.e., within inbred generations situation, GP of AEM for inbreeding tolerance traits was based on two scenarios. In Scenario A, when the full-variant-set was used for prediction, (i) additive effects, and (ii) dominance effects were considered in the genomic best linear unbiased prediction (GBLUP) model.

The additive model was:

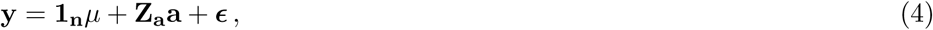

where **y** was the vector of the AEM of the examined trait, **1_n_** the unit vector, *µ* the overall mean, **Z_a_** the incidence matrix of additive genotypic effects, **a** the vector of additive genotypic effects that were assumed to be normally distributed with 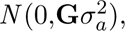 **G** denoted the additive relationship matrix which was calculated according to the first method of VanRaden (2008), and 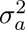 the additive genetic variance. The residuals ***ɛ*** also followed a normal distribution 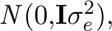 with **I** as the identity matrix, and 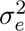 the residual variance.

The PA of GP was estimated by dividing the Pearson’s correlation (i.e., correlation between the observed and predicted means of the validation set) by the square root of the trait’s heritability.

The additive-dominance model considered both additive and dominance effects. This model was used to examine if there is a gain in PA by including dominance effects to the additive model:

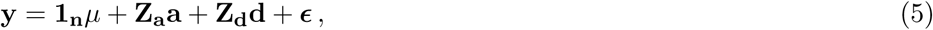

where **Z_d_** was the incidence matrix of dominance effects, **d** the vector of dominance genotypic effects assumed to be normally distributed with 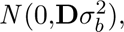 **D** denoted the dominance relationship matrix calculated according to Su et al. (2012), and 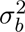 the dominance genetic variance. The R package *AGHmatrix* (Amadeu et al., 2023) was used to construct the additive and dominance relationship matrices.

Furthermore, the experimental design of this study allowed exploiting transcriptome information for prediction. In this case, model 4 was used, and the relationship matrix was estimated as 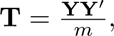 where **Y** was the matrix of gene counts which were normalized based on the CPM method, centered and standardized to a unit variance and had the dimensions *n × m* where *n* was the number of individuals (*n* = 852 for S_0_ or *n* = 1,202 for S_1_ genotypes), *m* the number of genes (*m* = 31,144), and **Y***^′^* was the transpose of **Y**.

In Scenario B, we compared the PA when using dVAR in contrast to rVAR as predictors in the GBLUP model. The performance of the prediction model was assessed based on a fivefold cross-validation repeated 100 times, where in each repetition, random 8,100 variants from dVAR and rVAR marker classes were used. The adjustment to include the same number of variants per marker class in the GP was performed to eliminate differences in PA due to the number of variants. Prediction in this scenario considered only the additive effects (model 4).

In the second step, i.e., across inbred generation situation, the additive, additive-dominance, and transcriptome models of GP were considered as described in detail above. GP was performed by using the inbreeding tolerance of the S_0_ genotypes in the S_0_ inbred generation to predict the inbreeding tolerance of the S_1_ genotypes in the S_1_ inbred generation. Specifically, the training set for the GP model comprised the genotypic (sequence variants or transcriptomic information) and phenotypic information (inbreeding tolerance) of the S_0_ genotypes, while the validation set comprised the genotypic information of their progenies (S_1_ genotypes).

All GP were performed using the *Sommer* package (Covarrubias-Pazaran, 2018) in R. Except stated otherwise, all computational methods were implemented in R v4.5.1 environment (R Core Team, 2021).

## Author Contributions

K.L.B. was involved in the conceptualization, data analysis, and writing. C.A. and S.K. were involved in RNA isolation and library preparation of the samples and review. V.S.B. was involved in the analysis of deleterious variants and review. V.P., A.W.S., J.B., A.K., J.S., J.W.R.M., M.H., and H.H. contributed to project design, conceptualization, funding acquisition, resources, collection of experimental data, and review. D.V.I. acquired the list of deleterious variants and contributed to project design and review. B.S. was involved in conceptualization, funding acquisition, project design, project coordination, and writing. All authors read and approved the last version of the manuscript.

## Acknowledgments

We would like to thank the German Federal Ministry of Agriculture, Food and Regional Identity (BMLEH) and the Federal Office of Agriculture and Food (BLE) for funding the ZucKar Project (FKZ: 281D116B21, 281D116C21, and 281D116D21). Computational infrastructure and support were provided by the Department of Digitization and Artificial Intelligence of Julius Kühn Institute, Germany and the high-performance computer Noctua 2 at the NHR Center Paderborn Center for Parallel Computing (PC^2^) of Paderborn University, Germany. We are grateful to Sanwen Huang and his colleagues for providing the list of deleterious variants (Wu et al., 2023).

## Data availability

The data sets are available in encoded form at Zenodo (https://doi.org/10.5281/zenodo.23312906) and will be made publicly available after the manuscript is accepted.

## Supporting Information

Additional supporting information may be found online in the Supporting Information section at the end of the article.

**Fig. 1:** Distribution of sequence and deleterious variants on the 12 chromosomes of potato and schematic representation of our experimental design.

**Fig. 2:** F*_ST_* values considering different subpopulations.

**Fig. 3:** Gene diversity of the studied germplasm.

**Fig. 4:** Minor allele frequencies and relationship between deleterious variants predicted by GERP (Wu et al., 2023) and SnpEff.

**Fig. 5:** Correlation between homozygous deleterious burden and genome-wide homozygosity.

**Fig. 6:** Correlation between homozygous deleterious burden and inbreeding tolerance traits.

**Table 1**: Likelihood ratio tests of inbreeding tolerance traits assessed in three different frameworks.

