## Supplementary Figures and Table for "Predicting inbreeding tolerance reveals opportunities for accelerated diploid hybrid potato breeding"


Baiyi et al.

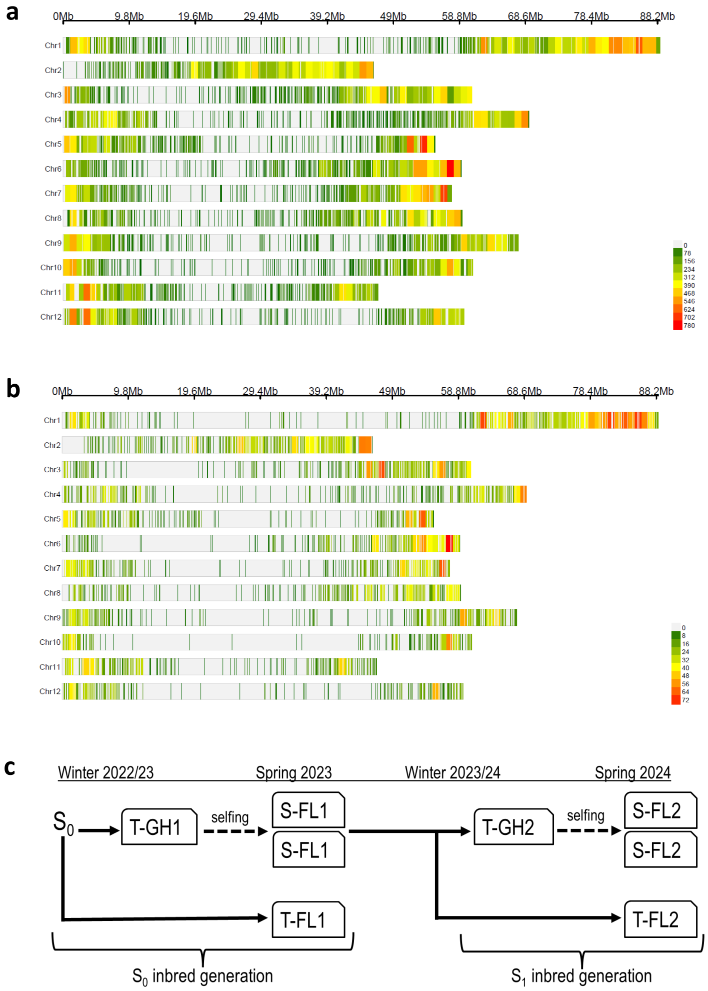


Supplementary Fig. 1: Distribution of (**a**) 95,492 sequence variants and (**b**) a subset of 8,383 deleterious variants with GERP score $\geq 2.75$ on the 12 chromosomes of potato in a 1 Mb window. (**c**) Schematic representation of our experimental design. Each box represents a trial location and solid and dashed arrows point to trials established from tubers and TPS-derived seedlings, respectively. The ”GH” and ”FL” in the trial name represents greenhouse and field trials, respectively, whereas, the ”1” and ”2” in the trial name represent the $S_0$ and $S_1$ inbred generation, respectively. The inbreeding tolerance of the $S_0$ and $S_1$ genotypes were assessed in the S-FL1 and S-FL2 trials via $S_1$ and $S_2$ families, respectively.

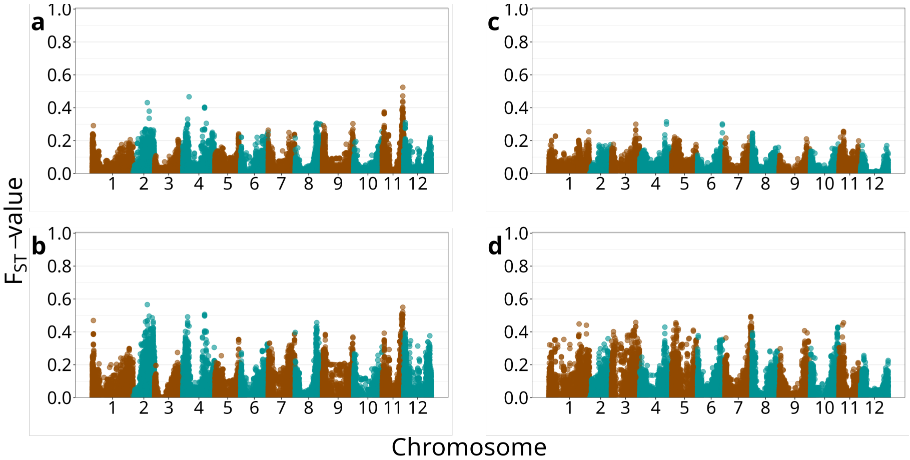


Supplementary Fig. 2: Manhattan plot showing $F_{ST}$ values based on 95,492 sequence variants when (**a**) considering as a subpopulation the genetic groups of breeder 1 in the $S_0$ inbred generation and (**b**) $S_1$ inbred generation and also the (**c**) $S_0$ and (**d**) $S_1$ inbred generations of breeder 2.

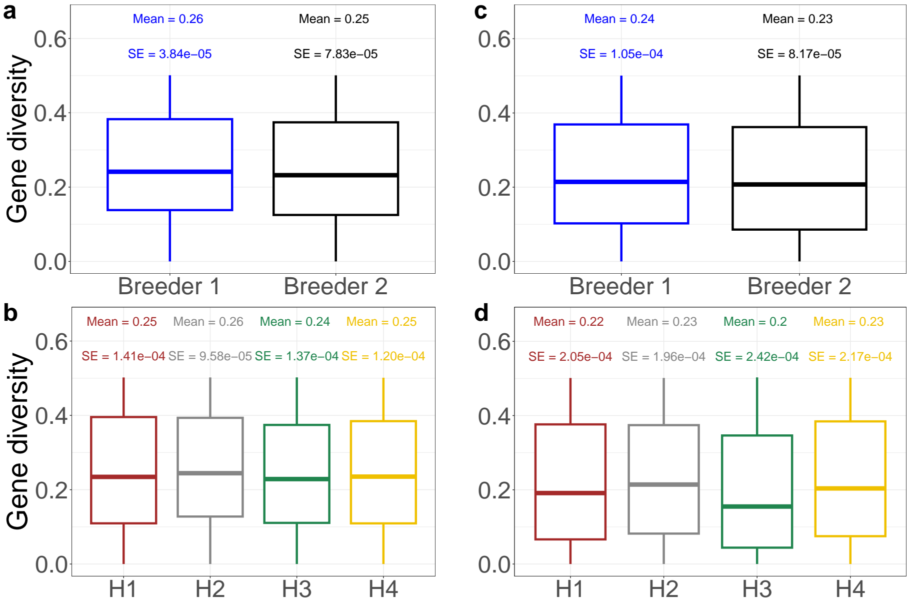


Supplementary Fig. 3: Boxplot of the gene diversity of germplasm on a breeder and genetic group basis of (**a**,**b**) $S_0$ and (**c**,**d**) $S_1$ inbred generations. The standard error (SE) was estimated using a bootstrapping strategy.

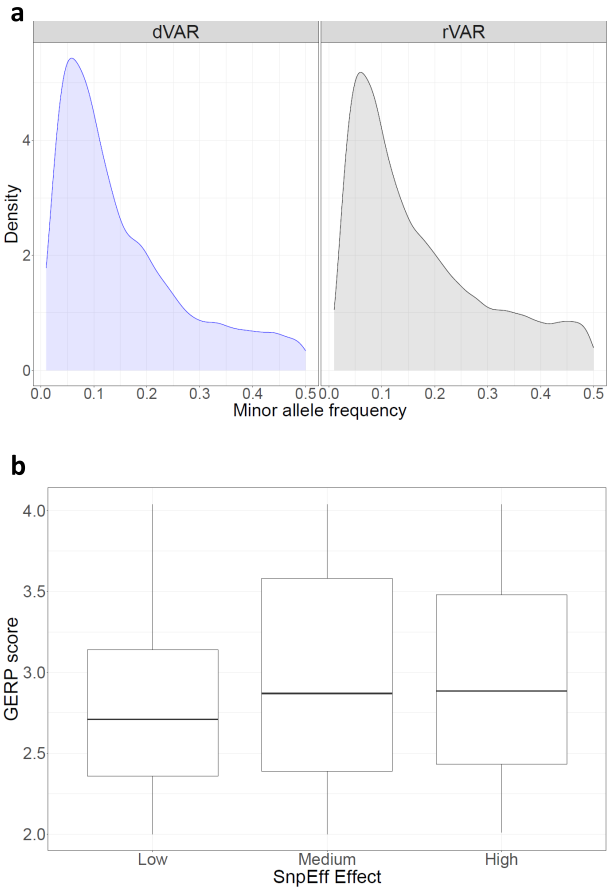


Supplementary Fig. 4: (**a**) Density distribution of the minor allele frequencies of 8,383 deleterious variants (dVAR) with GERP score $\geq 2.75$ and 78,807 random variants (rVAR) and (**b**) the relationship between the GERP score of each dVAR and it's SnpEff predicted effects.

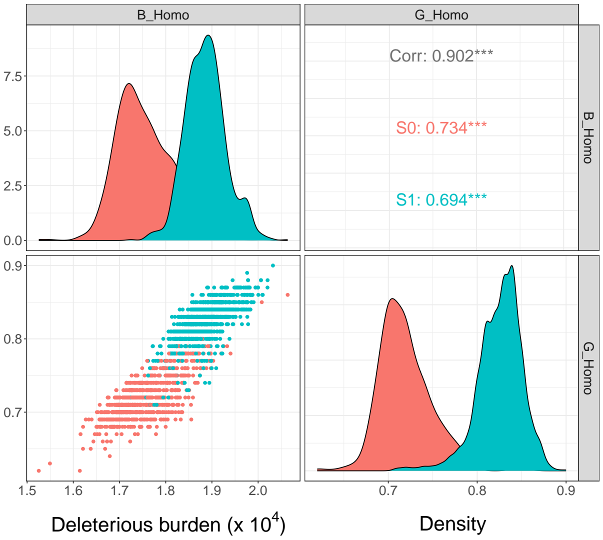


Supplementary Fig. 5: Correlation of homozygous deleterious burdens (B_Homo) estimated from 8,383 deleterious sequence variants with GERP $\geq 2.75$ and genome homozygosity (G_Homo) based on 95,492 sequence variants.

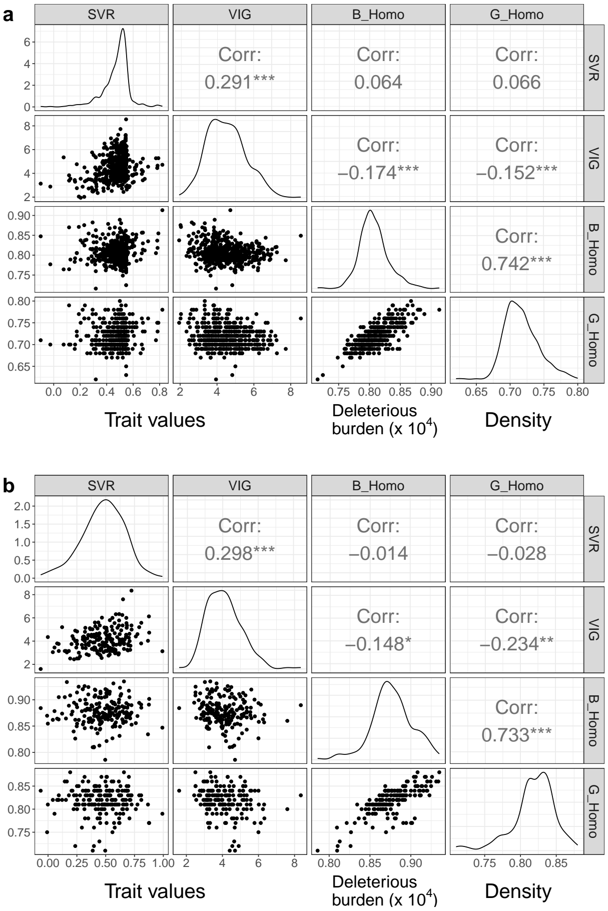


Supplementary Fig. 6: Relationship between homozygous deleterious burdens (B_Homo) estimated from 3,272 deleterious sequence variants with GERP $> 3.5$, genome homozygosity (G_Homo) based on 95,492 sequence variants and inbreeding tolerance assessed as survival rate (SVR) and vigor (VIG) of progenies created by selfing (**a**) $S_0$ and (**b**) $S_1$ genotypes.

Supplementary Table 1: Model selection based on likelihood ratio tests of inbreeding tolerance assessed as survival rate (SVR) and vigor (VIG) of $S_0$ and $S_1$ genotypes in the $S_0$ and $S_1$ inbred generations, respectively. Framework 1 assumed a homogeneous genetic variance and homogeneous residual variance for the null model and a homogeneous genetic variance and heterogeneous residual variance across locations for the alternative model. The selected model is highlighted in the column ”Best fit”. The null model in Framework 2 was the selected model from Framework 1, whereas the alternative model assumed a breeder-specific genetic variance and a residual variance corresponding to the selected model of Framework 1. The null model in Framework 3 was the selected model from Framework 1, while the alternative model assumed a pool-specific genetic variance and a residual variance corresponding to the selected model of Framework 1. Log Lik denotes the log likelihood value. A chi-square ($\chi^2$) test was used to estimate the p-value

| inbred generation | Trait | Log Lik (null) | Log Lik (alternative) | p-value | Best fit |
| --- | --- | --- | --- | --- | --- |
| $S_0$ genotypes | | | Framework 1 | | |
| | SVR | 2655.95 | 2849.40 | 1.52e-83 | Alternative * |
| | VIG | -725.30 | -719.73 | 1.10e-02 | Alternative * |
| | | | Framework 2 | | |
| | SVR | 2849.40 | 2887.46 | 2.67e-18 | |
| | VIG | -719.73 | -681.26 | 1.97e-17 | |
| | | | Framework 3 | | |
| | SVR | 2849.40 | 2890.98 | 3.73e-17 | |
| | VIG | -719.73 | -661.72 | 3.76e-24 | |
| $S_1$ genotypes | | | Framework 1 | | |
| | SVR | 675.39 | 686.09 | 8.67e-05 | Alternative * |
| | VIG | -403.24 | -363.20 | 2.94e-17 | Alternative * |
| | | | Framework 2 | | |
| | SVR | 686.09 | 691.46 | 4.65e-03 | |
| | VIG | -363.20 | -361.50 | 6.51e-02 | |
| | | | Framework 3 | | |
| | SVR | 686.09 | 692.63 | 4.48e-03 | |
| | VIG | -363.20 | -360.85 | 3.19e-01 | |
